# On the significant role of O-antigen in *E. coli* biofilm morphogenesis

**DOI:** 10.64898/2026.12.02.770838

**Authors:** Macarena Siri, Yaoqin Hong, Carolina Sotelo Guzman, David Naylor, Makrina Totsika, Cécile M. Bidan

## Abstract

Bacterial biofilm formation highly impacts medicine and the food industry. During biofilm formation, the bacterial cell envelope acts as a crucial morphogenetic layer, where biophysical properties act as instructive cues during multicellular development. Among bacterial cell envelope components, O-antigen (OAg), an abundant surface polysaccharide extending from lipopolysaccharide (LPS), is well positioned in wild strains to mediate intercellular, envelope-matrix, and hydration-dependent interactions. Yet, the contribution of the OAg during the biofilm extracellular matrix (ECM) development and organization is not fully understood. To study this, we chromosomally repaired the defective OAg biosynthetic pathway in two biofilm-forming *E. coli* K-12 strains producing different ECM structures to generate isogenic OAg producing (OAg^+^) counterparts. The results show that restoration of the OAg in *E. coli* affects biofilm organisation, selectively altering the polysaccharide-associated organization of the ECM while leaving the amyloid core structure of curli largely unchanged. These findings suggest that the bacterial cell envelope state can be manipulated either to destabilise recalcitrant biofilms or to engineer structured and stable biofilms for biotechnology and bioremediation purposes.

## Introduction

Microorganisms in natural environments often form highly organized multicellular communities known as biofilms. In this lifestyle, microbial cells are encased in a self-produced and dynamically remodelled extracellular matrix (ECM), which confers resilience to physical and chemical stresses.^1^ The ubiquitous nature of biofilm-forming microbial communities presents significant challenges in both medical and industrial settings.^2^ In clinical environments, biofilms contribute to persistent infections by enhancing bacterial tolerance to antibiotics and host immune responses.^3–6^ In industrial settings, the development of biofilms can cause operational failures, contamination, and corrosion on surfaces such as pipes, and water filtration systems.^7^ Conversely, the resilient nature of biofilms has been increasingly harnessed in biotechnology,^8^ where their collective metabolic capacity supports the production of high-value compounds,^9^ and for sustainable material development and environmental remediation.^4,7^

The success of biofilm-based applications, as well as strategies to mitigate biofilm-associated complications, is challenged by the complex microbial interactions and adaptive, dynamic behaviour of biofilm communities.^7–9^ Biofilm development is a highly coordinated, multistage process that begins with the initial attachment of bacterial cells or aggregates to a surface, where adhesins and flagella are expressed in a spatiotemporal manner.^10^ As the biofilm matures, ECM components, primarily polysaccharides and proteinaceous fibres, together with extracellular nucleic acids and lipids, are synthesised to provide structural integrity and support biofilm expansion.^10^ On solid surfaces, biofilms often develop striking macrocolony architectures that reflect the spatial organisation of cells in distinct physiological states within the encasing ECM. *Escherichia coli* K-12 AR3110 is a widely used model organism that forms macrocolony biofilms exhibiting a characteristic morphology defined by a radial, three-dimensional buckling and wrinkling pattern.^11^ This pattern primarily arises from the interplay between two major ECM components, pEtN-cellulose and curli, which together form the structural scaffold and determine the mechanical properties of AR3110 biofilms.^11–13^ AR3110 therefore provides a tractable system for dissecting how cellular and acellular factors shape multicellular and ECM organisation.

Beyond established matrix determinants, emerging evidence indicates that the bacterial cell envelope provides an additional morphogenetic layer that shapes biofilm organisation.^14^ Recent work defining a “Goldilocks” range of membrane fluidity required for stable biofilm formation further suggests that envelope biophysical properties act as instructive cues during multicellular development.^15^ Together, these findings support a broader view in which the envelope functions not simply as a passive scaffold, but as an active regulatory system whose components influence biofilm morphogenesis. This broader envelope-centred perspective raises the possibility that major surface polysaccharides may also function as morphogenetic determinants in biofilm communities.

Like many bacterial species, *E. coli* synthesise a plethora of cell surface polysaccharides and exopolysaccharides.^16–18^ Among these, O-antigen (OAg), the long chain surface polysaccharide extending from lipopolysaccharide (LPS), is the most abundant covalently anchored surface polymer in wild strains and is well positioned to mediate intercellular, envelope-matrix, and hydration-dependent interactions (**Figure 1a and b**).^19^ However, all K-12 strains, including AR3110 and W3110, lost the ability to synthesise OAg during laboratory domestication (OAg-).^17,20^ Consequently, decades of *E. coli* macrocolony biofilm research have mostly been performed with a strain (and envelope) missing a major polymer that, by its size, steric properties and hydration capacity, is predicted to function as an additional component of the envelope morphogenetic code.

**Figure 1.**
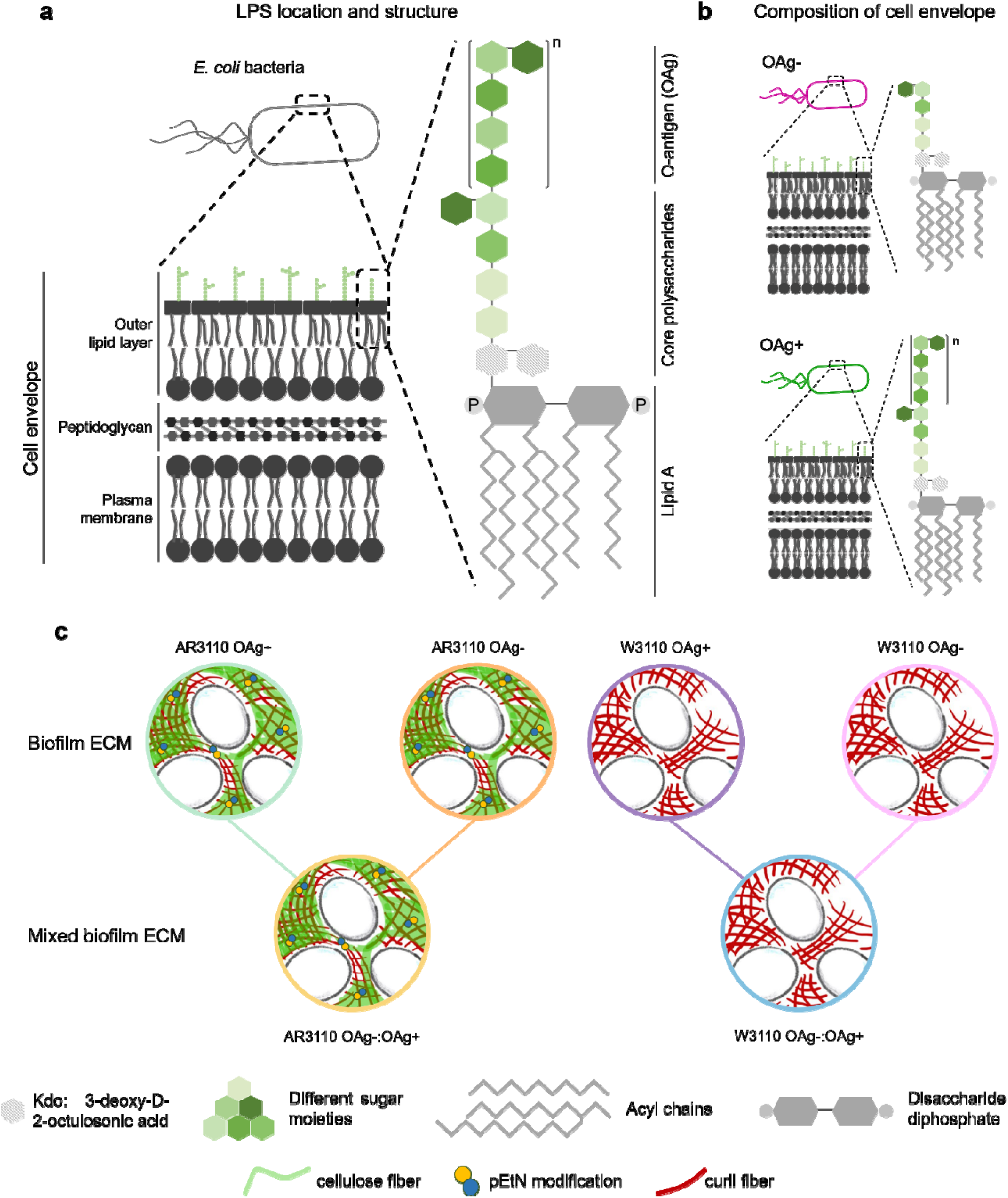
Experimental concept. (a) LPS location and structure. The O antigen (OAg) is highlighted in green. (b) Scheme of the composition of the bacterial cell envelope in OAg- and OAg+ E. coli strains. OAg- bacteria were drawn in bright pink throughout the study, to depict cell labelling with fluorescent protein mCherry. OAg+ bacteria were drawn in bright green throughout the study, to depict cell labelling with green fluorescent protein (GFP). (c) Scheme describing different strains used to produce the biofilms in this study, with their main ECM components schematically depicted.

Here we hypothesise that restoration of OAg production in K-12 would affect biofilm morphogenesis and architecture. To test this hypothesis, we chromosomally repaired the defective OAg biosynthetic pathway in K-12 strain W3110 and in its cellulose-synthesising derivative AR3110, generating isogenic OAg producing (OAg^+^) counterparts. This genetically robust strain set allowed us to investigate how reinstating a major surface polymer absent from canonical K-12 models influences multicellular and ECM organisation in macrocolony biofilms (**Figure 1**).

## Results

### Restoration of OAg in E. coli K-12 does not affect bacterial fitness

We repaired OAg synthesis in both AR3110 and W3110 strains through scarless chromosomal insertion of a functional *wbbL* gene, thereby repairing the defective OAg biosynthetic pathway. Consistent with previous studies,^17,21^ the derived OAg^+^ strains produced LPS with a distinctive ladder-like pattern, with each molecular-weight band corresponding to OAg molecules of increasing chain length (**Figure S1a**). We assessed growth kinetics in planktonic liquid cultures using OD_600_ and biofilm macrocolony expansion by measuring surface area over time. We studied the growth kinetics of bacteria with and without OAg in liquid culture. The results show faster growth kinetics for OAg^+^ strains but this trend is only significant for W3110 (**Figure S1 b-c**).

### OAg enhances E. coli biofilm expansion while reducing surface density

After 5 days of growth, AR3110 OAg^+^ biofilms displayed suppressed wrinkling and significantly increased size (514 ± 52 mm^2^), compared to their OAg^-^ counterparts (385 ± 47 mm²; **Figure 2a)**.

**Figure 2.**
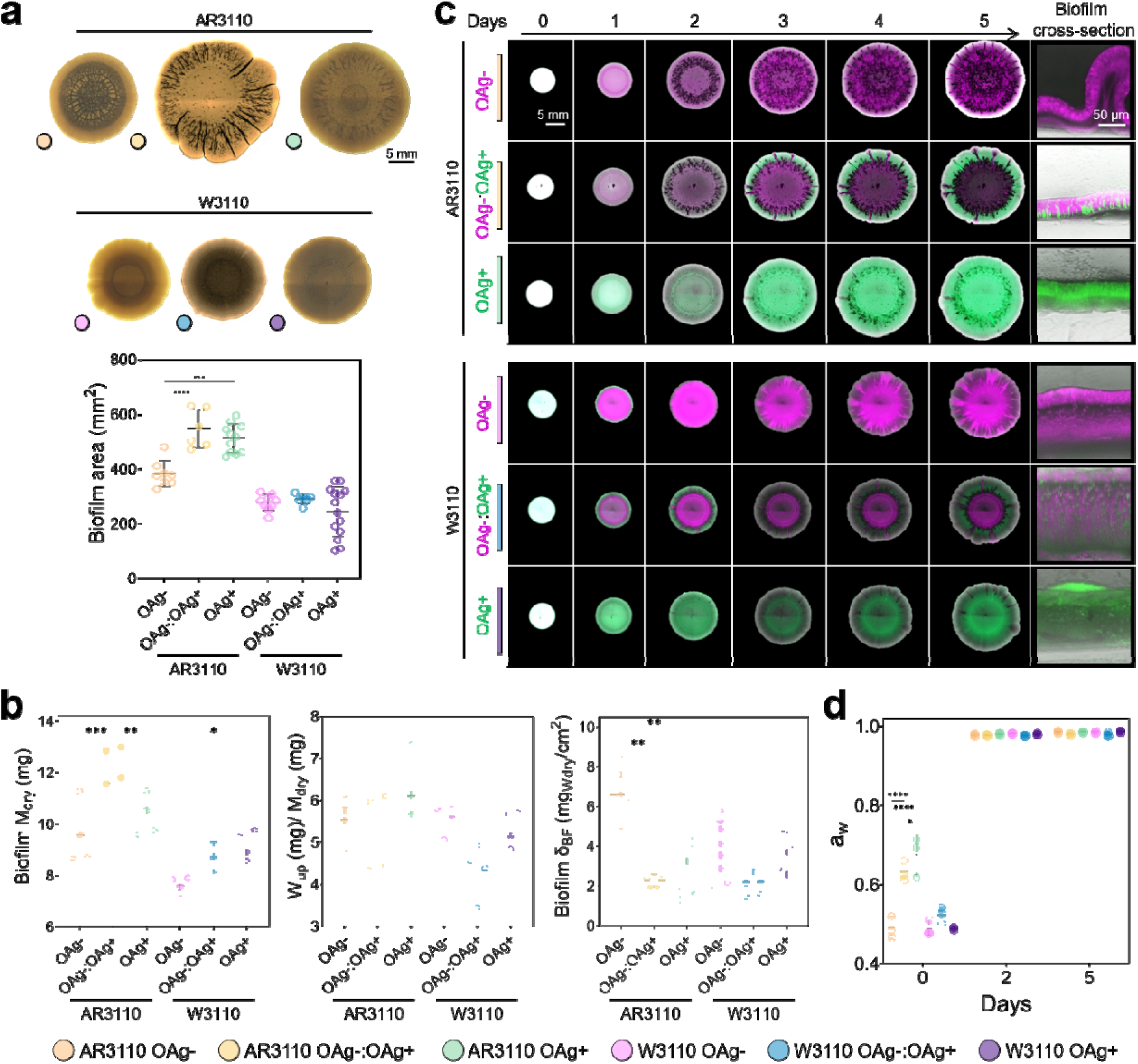
Growth kinetics of 5-day old E. coli K-12 biofilms. (a) Representative top views of the 5-day-old OAg- and OAg+ biofilms in the study (top). Biofilm area measurements (bottom). n=5-9. (b) Biofilm dry mass (M_dry_), biofilm water uptake, and density. N=4. (c) Representative snapshots of the biofilm kinetics in Figure S2a (scale bar= 5 mm), and a representative confocal microscopy of each biofilm cross-section at the end-point of the biofilm growth. N=3. The bacteria were tagged with mCherry if they were OAg- or with GFP if they were OAg+ to differentiate one from the other. Scale bar= 50 µm. (d) Water activity of each biofilm measured at the time of bacteria seeding (0 days), 2 days after seeding, and at the final time point of the growth period (5 days). N=3. Statistical analysis was done with One- way ANOVA or Kruskall Wallis depending on the normality test (p<0.001, *** | p<0.01, ** | p<0.05, * | ns = non- significant).

In W3110 biofilms, which produce curli but lack cellulose, OAg restoration only led to a modest and statistically non-significant decrease in macrocolony size marked by a large data distribution (246 ± 90 mm² for OAg^+^, 279 ± 29 mm² for OAg^-^) and little detectable change in morphology (**Figure 2a)**. To determine whether OAg+ cells can also influence neighbouring OAg- cells in the biofilm, we mixed bacterial suspensions at a 1:1 ratio. Mixed populations consistently produced biofilms with reduced wrinkling and larger colony areas relative to pure OAg- populations, but with more wrinkling and similar area than pure OAg+ biofilms (**Figure 2a, b**). In AR3110, mixed macrocolonies expanded to 549 ± 69 mm², while mixed W3110 biofilms showed no further expansion (293 ± 19 mm²). This intermediate phenotype found in AR3110 shows that OAg-dependent architectural effects do not require population homogeneity and can arise even when only part of the bacterial community expresses OAg.

To test whether these architectural changes and expansion in biofilm size reflect simple increases in biomass, we measured wet and dry mass and calculated biofilm surface density (dry mass per area).^13^ Although total dry mass increased from OAg- to OAg+ biofilms, AR3110 OAg+ colonies distributed this biomass across a larger area, resulting in significantly lower dry mass per unit area than AR3110 OAg- colonies (**Figure 2b**). Water uptake per gram of dry mass did not differ markedly, indicating that bulk matrix production per biomass was similar. In contrast, no significant surface density differences were observed between W3110 OAg- and OAg+ biofilms. These data show that, in AR3110, OAg promotes lateral biofilm expansion and reduces local packing through wrinkling rather than simply promoting the production of additional biomass or matrix synthesis. In W3110, density remained unchanged, consistent with its limited architectural response to OAg production (**Figure 2b**). Importantly, these findings confirm that the larger OAg+ biofilms do not arise from increased cell numbers, which may reflect changes in biofilm development impacted by OAg production (**Figure S1b and c**), but instead reflect changes in ECM production and organization.

### OAg producing bacteria are spatially segregated in mixed biofilm populations

Given that mixed OAg-:OAg+ populations produced larger colonies than OAg- alone (**Figure 2a**), we next asked whether the spatial organisation of the bacteria would vary between OAg^-^ and OAg^+^. To resolve this, we followed the organisation of mixed macrocolonies using fluorescently tagged strains; OAg^-^ bacteria (mCherry), or OAg^+^ bacteria (GFP) (**Figure 2c**, **Figure S2 and S3**). The videos acquired showed that OAg^-^ bacteria labelled fluorescently with mCherry stayed closer to the inner zone of the W3110 and AR3110 biofilms, while the fluorescently GFP-tagged OAg^+^ bacteria spread closer to the outer rim during the growth of the biofilm (**Figure 2c**). In both AR3110 and W3110 backgrounds, OAg+ cells consistently occupied the expanding outer region of the colony, whereas OAg- cells accumulated toward the centre (**Figure 2c, S2**). This radial separation emerged since day 1 and remained stable throughout the five-day development period, indicating a reproducible OAg-dependent spatial segregation pattern at the colony perimeter (**Figure S3**).

Cross-sectional imaging further revealed a second layer of spatial organisation. OAg+ cells were enriched along the agar–biofilm interface, while OAg- cells localised predominantly in the air-biofilm interface layers (**Figure 2c, S1e**). Although this observation is more striking in the AR3110 strain and weaker in the W3110 strain, it indicates that OAg status influences both lateral and vertical positioning of cells within the biofilm, creating a structured biofilm architecture in which the two populations occupy spatially distinct niches. Rather than mixing uniformly, mixed populations self-organise into a radially expanding OAg+ leading edge, with OAg- remaining concentrated in the colony interior and upper layers.

### OAg influences early spatial cell organisation during colony seeding

Because initial cell–surface interactions can shape the spatial template from which macrocolonies develop, we first asked whether OAg alters the physical environment of the inoculum. Water activity is the ratio of the water vapor pressure of a substance to the vapour pressure of pure water at the same temperature and at equilibrium and therefore reflects the availability of water to impact microbial physiology.^22^ The water activity of a sample gives information on the bulk water (loosely retained) in the sample. AR3110 OAg+ inocula displayed significantly higher water activity than AR3110 OAg- inocula at the seeding stage, indicating increased retention of loosely bound water (**Figure 2d**). No differences were observed for W3110.

We next examined whether OAg affects spatial cell deposition during droplet drying. As expected for evaporation-driven flows, all inocula formed a characteristic “coffee-ring” pattern,^23^ with dense deposition at the droplet edge and sparser populations toward the centre. In mixed W3110 inocula, OAg+ cells reproducibly accumulated closer to the outer perimeter of the ring than OAg- cells (**Figure S3**). However, this positional bias was weaker in AR3110 backgrounds (**Figure S3b**). Together, these results show that OAg modifies hydration at the inoculum stage and subtly shifts early spatial cell deposition, resulting in distinct starting arrangements that precede biofilm expansion.

### OAg alters ECM organisation in E. coli biofilms

Given the striking effects of OAg on macrocolony-scale morphology, we next examined whether OAg influences the internal architecture of the ECM by confocal microscopy using Direct Red 23,^24^ a dye with affinity for both curli and pEtN-cellulose fibers (**Figure 3**). Images of AR3110 OAg- biofilm cross-sections showed their characteristic layered organisation,^11,25,26^ with planar, horizontally aligned ECM layers adjacent to the interfaces with agar and air respectively, and a central region of vertically oriented fibres.^12^ The presence of OAg expressing cells in the mixed, and in the pure AR3110 OAg^+^ biofilms contributed to changes in this arrangement. In the mixed biofilms, the presence of AR3110 OAg^+^ bacteria translates into layers less defined than the typical arrangement of the parent strain (**Figure 3a**). For the AR3110 OAg^+^ only biofilms, the matrix arrangement obtained was different from the AR3110 OAg^-^ biofilms. The ECM matrix seemed to have two distinct sections, a top layer that showed very low fluorescence emission, and a bottom layer that showed a strong fluorescence emission, together with a visibly packed arrangement. The presence of OAg in the biofilms reduced buckling as suggested by the wrinkling ratio (**Figure S4a**).

**Figure 3.**
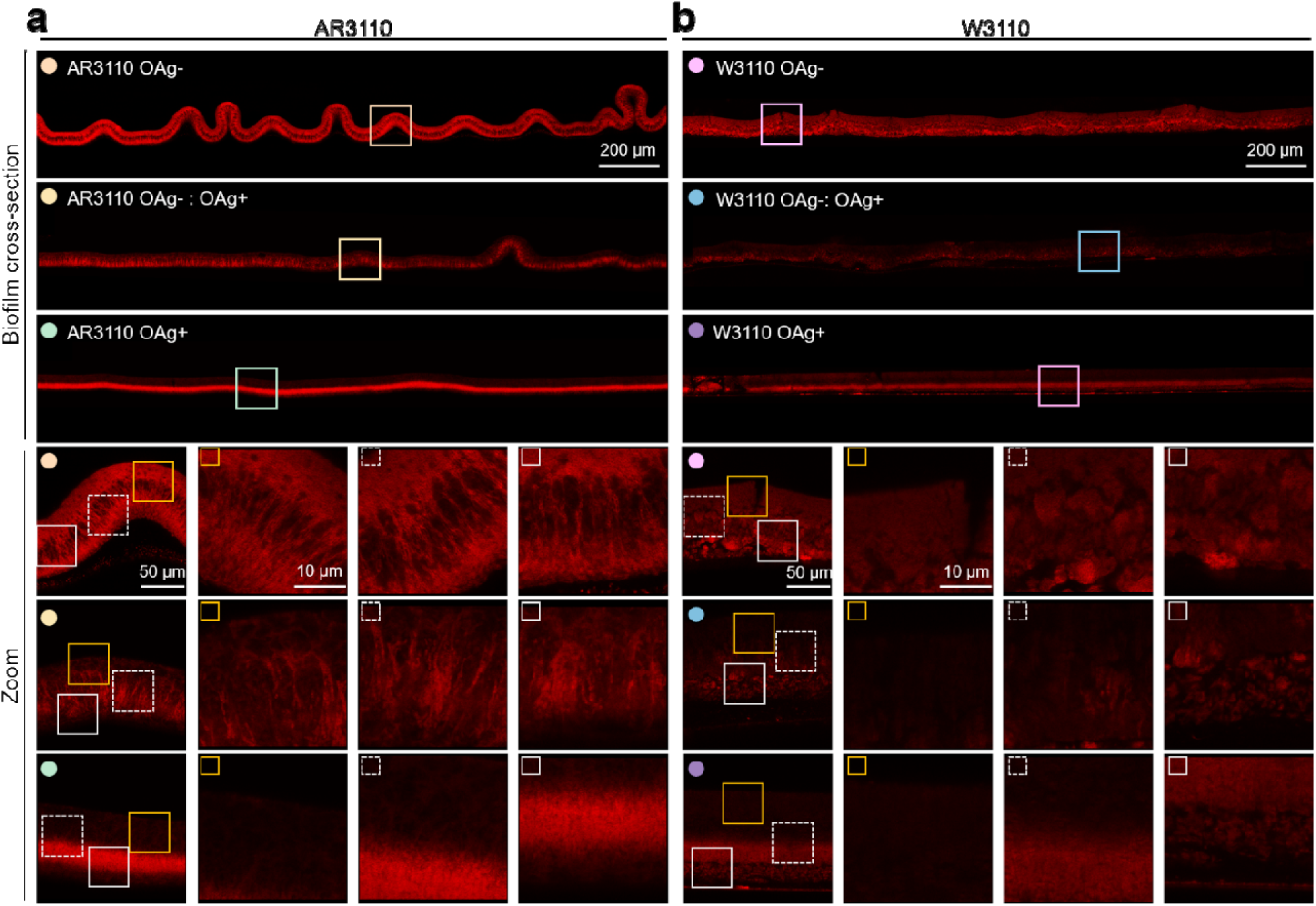
Confocal micrographs of E. coli K-12 biofilm cross-sections. Overview of cross-sections of (a) AR3110 and (b) W3110 E. coli biofilms. The matrix of the biofilms was stained with Direct Red 23, a dye with affinity for ECM (curli amyloid fibers and pEtN-cellulose). n=6. We included zoom of each overview (indicated by a square respecting the colour code) to show details of the architectural arrangement of each biofilm.

For W3110, which lacks cellulose, ECM organisation in the biofilm is typically patch-like and less ordered (**Figure 3b**). OAg restoration in this strain, resulted in an altered ECM arrangement, yielding a more compact lower matrix layer and a low-fluorescence upper layer resembling that observed in AR3110 OAg+. Despite this reorganisation, all W3110 strains maintained a wrinkling ratio of ∼1 (**Figure S4a**). Biofilm thickness was also altered and increased in the presence of OAg (**Figure S4b**).

### OAg alters E. coli biofilm ECM mesh properties

A higher emission of biofilm matrix stained with Direct Red could be understood as a higher matrix density. If this were true, a given free molecule in the ECM would have a slower diffusion as the matrix density increases. To determine how these architectural differences relate to ECM mesh properties, we assessed the diffusion of molecules through this mesh with fluorescence recovery after photobleaching (FRAP) experiments using 150 kDa FITC-dextran as a fluorophore (**Figure 4 and 5**). The biofilms were stained with Dextran-FITC, a dye that has no particular affinity for any ECM component (**Figure 4a**).^27^ We measured the recovery time of the fluorophore’s fluorescence (halftime, T) in the top, middle and bottom parts of the matrix in AR3110, OAg^+^, OAg- and mixed OAg-:OAg+ (**Figure 4b–c**). The AR3110, OAg- and mixed OAg-:OAg+ biofilms showed similar fluorescence recovery kinetics across the top, middle, and bottom regions, indicating comparable mesh organisations (**Figure 4b–c**; **Figure S5**). By contrast, AR3110 OAg+ biofilms exhibited region-specific diffusion behaviour, with the top and middle zones recovering fluorescence significantly faster than both the bottom zone and OAg- controls (**Figure 4a-c**), indicating that OAg creates a spatially heterogeneous ECM mesh, with looser upper regions and denser packing near the cell-substrate interface. In W3110, FRAP revealed that OAg+ biofilms had uniformly slower recovery times than OAg- biofilms, consistent with a tighter overall ECM mesh (**Figure 4d**). Together, these observations indicate that OAg alters ECM architecture at multiple scales by modifying matrix layering, local packing density, and the effective porosity experienced by diffusing molecules. These architectural changes parallel the earlier observations of altered hydration and colony expansion, indicating that OAg influences both the physical arrangement of the matrix and its material properties.

**Figure 4.**
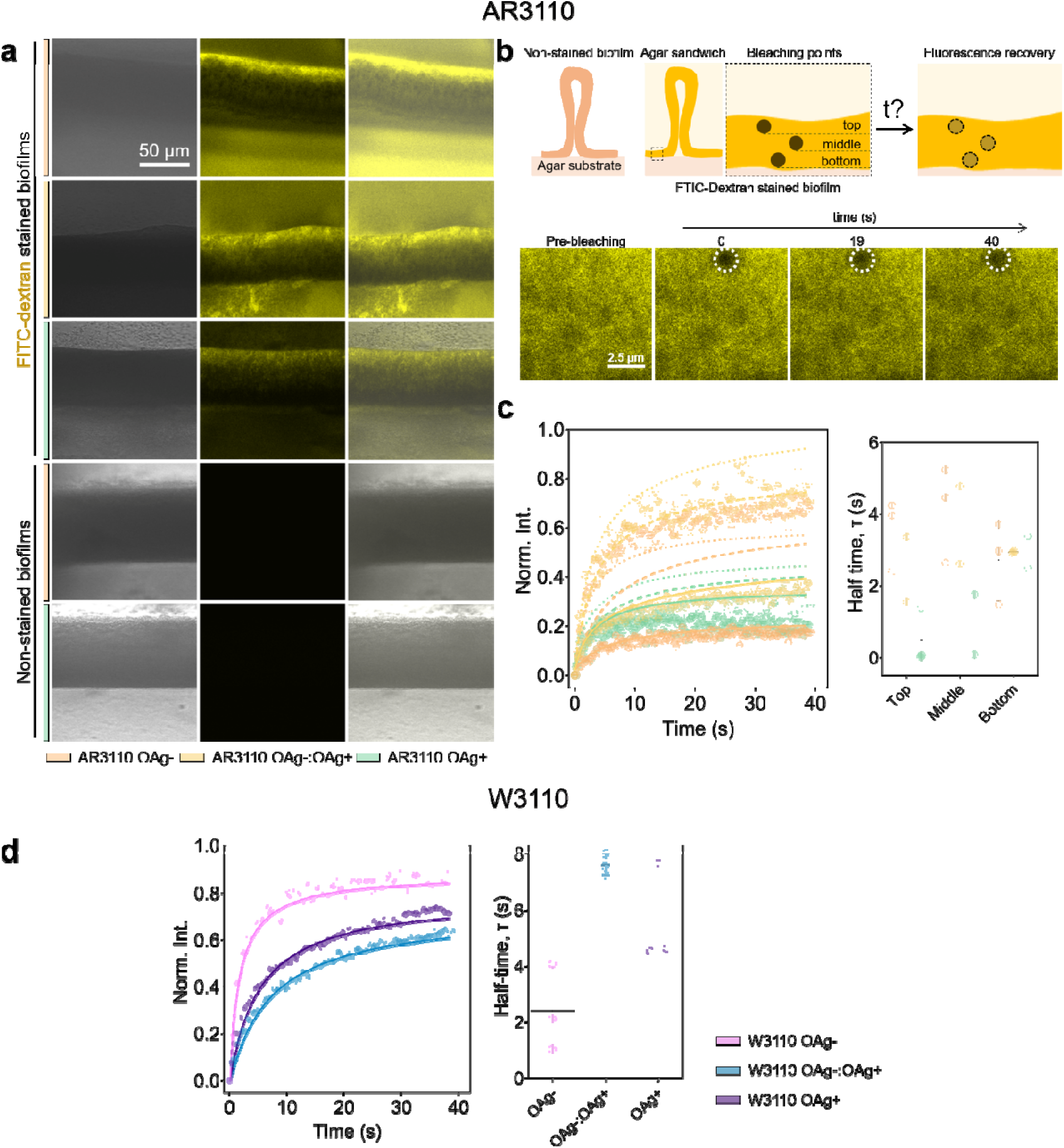
Fluorescence Recovery After Photobleaching (FRAP) experiment on E. coli K-12 AR3110 and W3110 biofilms using FITC-dextran 150 kDa. (a) Control confocal images of the biofilm cross-sections used in this experiment with and without FITC-dextran staining. (b) Descriptive sketch of the experiment with snapshots of the most important steps of the experiment. (c) Fluorescence recovery curves of the different sections of the AR3110 biofilms measured (left), and the half time average for each measured in each biofilm (right). Measures were done in three independent biofilms, where the top, middle, and bottom bleaching points were chosen randomly in 10 different areas per biofilm. (d) Fluorescence recovery curves of the different W3110 biofilms measured (left), and the half time average for each measured in each biofilm (right). Measures were done in three independent biofilms, where the different bleaching points were chosen randomly in 10 different areas per biofilm.

**Figure 5.**
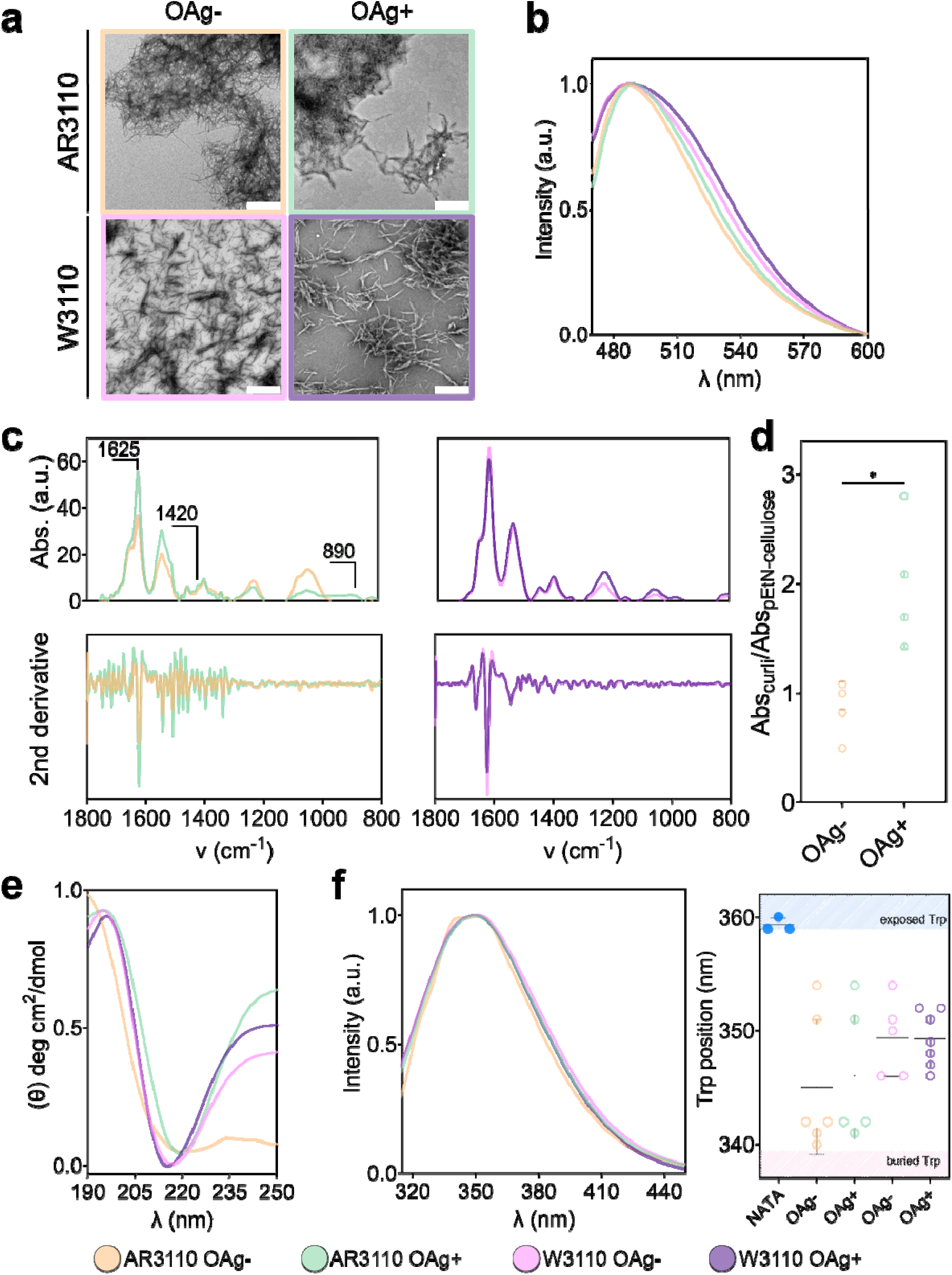
Purified fiber structure from OAg- and OAg+ E. coli biofilms. (a) T.E.M microscopies of the fibers obtained after ECM extraction from the biofilms. Scale bar= 500 nm. (b) Emission spectra of the ThioT probe bound to the fibers. (c) Representative ATR-FTIR spectra of the purified fibers. The region shown corresponds to the fingerprint regions of proteins (1700 – 1400 cm^-1^), and carbohydrates (1200 – 800 cm^-1^). Each sepctra has their second derivative spectra below. (d) Ratio between the protein and carbohydrate portion of the AR3110 purified fibers. We calculated the ratio using the values of the area under the curve from the ATR-FTIR spectra in **c.** (e) CD spectra of the purified fibers. (f) Tryptophan emission of the purified fiber, and the position of the maximum of each spectrum. The position of the maxima of soluble tryptophan (NATA) is put as reference of the maximum exposure possible for tryptophan. In all cases, N=6. Statistical analysis was done with One-way ANOVA or Kruskall Wallis depending on the normality test (p<0.001, *** | p<0.01, ** | p<0.05, * | ns = non-significant).

### OAg alters ECM fibre structure and reduces pEtN-cellulose content in AR3110 biofilms

The earlier results suggested that OAg may influence biofilm development at both early and late stages, first, through interactions with water at the agar substrate surface (**Figure 2 and 3**), and second, through interactions with ECM components that affect matrix organisation (**Figure 4**).

If OAg directly participates in matrix organisation, we suspected that it should also influence the structural composition of the ECM fibres. To test this, we purified curli/pEtN-cellulose fibres from AR3110 biofilms, as well as curli fibres from W3110 biofilms and characterised their structure (**Figure 5**). Transmission Electron Microscopy (TEM) imaging confirmed the presence of abundant needle-like fibrillar structures in all samples (**Figure 5a**). Consistent with these structures containing amyloid fibres, thioflavin T (ThioT) fluorescence revealed strong enrichment of β-sheet content (**Figure 5b**). ThioT is a molecular probe that rotates while unbound in water but emits when bound to β-sheet rich structures like amyloid fibers.

Attenuated total reflectance – Fourier transform infrared (ATR-FTIR) spectroscopy was used to study the structure of the extracted fibers. We focused the analysis on the fingerprint regions for proteins (1700 – 1200 cm^-1^) and for carbohydrates (1200 – 800 cm^-1^) for the AR3110 fibers, and the fingerprint region for proteins for the W3110 fibers (**Figure 5c**). Within the protein fingerprinting region, we focused on the Amide I’ (1700 – 1600 cm^-1^), which reports on changes of structure. For both AR3110 and W3110, no differences in this region were observed in the spectra irrespectively of the presence of the OAg. All spectra presented a sharp and intense signal at ∼ 1620 cm^-1^ assigned to β-sheet and expected for amyloid fibers.^24,28–30^ The carbohydrate portion of the AR3110 fibers spectra presented signal at 1025 cm^-1^, corresponding to the stretching vibration C−O of secondary alcohols, as well as differences in the definition of the peaks of 1070 and 1040 cm^-1^ referring to COH stretching, COC and CO ring vibrations in polysaccharides, and CPO stretching (**Figure S6a**). We used the areas under the peaks of the β-sheet signature (1640 – 1600 cm^-1^) and the carbohydrate region^12^ to estimate the curli/pEtN-cellulose ratio within each spectrum of AR3110 fibers (**Figure 5d**). The ratio between the protein component (curli) and carbohydrate component (pEtN-cellulose) seems to increase in the presence of OAg on bacteria outer membrane. AR3110 OAg^-^ fibers showed a lower ratio than AR3110 OAg^+^ fibers suggesting a higher carbohydrate content (0.85 ± 0.25, and 2.00 ± 0.59, respectively). Thus, the presence of OAg on bacteria outer membrane seems to result in ECM fibers with lower levels of pEtN-cellulose content. Moreover, we can estimate a “crystallinity index” of the carbohydrate portion in the AR3110 fibers by looking at the peaks around 1430 cm^-1^ (crystallinity band) and 890 cm^-1^ (amorphous band). We observed that the crystallinity of pEtN-cellulose in the AR3110 OAg^+^ fibers decreases compared to AR3110 OAg^-^ fibers (**Figure S6a**). We fitted each ATR-FTIR spectrum to study the secondary structure composition of the OAg^-^ and OAg^+^ curli fibers; where no significant differences were observed (**Figure S6b**). Circular dichroism spectroscopy confirmed that while the structure of the W3110 fibers did not vary in presence of OAg, noticeable changes occurred in the structure of AR3110 fibers, possibly due to changes in their carbohydrate content (**Figure 5e**).^12^

Curli fibers are made of CsgA monomers containing one tryptophan (Trp) each. This solvatochromic amino acid is sensitive to changes of its environment and can thus be used to report on changes in protein structure (**Figure 5f**).^31^ Trp fluorescence emission maxima remained unchanged in the presence of OAg, indicating that curli structure is largely preserved.

Altogether, the results suggest that the presence of OAg induced a change in either i) the production of pEtN-cellulose, or ii) the way curli interacts with pEtN-cellulose in AR3110 fibers. However, OAg does not seem to alter the production nor the structure of curli fibers.

Together, these analyses show that OAg selectively alters the polysaccharide-associated component of the AR3110 ECM while leaving the amyloid core structure of curli largely unchanged. In AR3110, the presence of OAg is associated with reduced pEtN-cellulose content and altered cellulose structural properties, whereas no corresponding changes were observed in W3110 curli fibres, consistent with the absence of cellulose in this background.

## Discussion

We explored how biofilm formation is influenced by OAg, a key component of LPS on the *E. coli* cell surface lost during K-12 strain domestication and not yet studied in this context. OAg is the dominant surface polymer in wild-type *E. coli* (and many Gram-negative bacteria) and is therefore, *a priori*, well positioned to influence cell-cell, cell-ECM, and cell-surface interactions during biofilm development.^32^ Consistent with this, our recent work showed that OAg loss can be advantageous under specific stresses (e.g. bile salts), suggesting domestication may have removed a meaningful envelope state rather than a neutral decoration.^17,33^ Here we assessed the behaviour upon OAg restoration of two biofilm-forming *E. coli* K-12 strains differing in their ECM composition: AR3110 bacteria mainly produce pEtN-cellulose and curli amyloid fibers as main components, while W3110 bacteria only produce curli amyloid fibers.

At biofilm seeding, AR3110 OAg+ inocula showed higher water activity than OAg-, whereas no comparable shift was detected in W3110 (Figure S3). In parallel, droplet drying generated the expected coffee-ring deposition in all conditions,^23^ but mixed W3110 inocula reproducibly enriched OAg+ cells toward the outer ring perimeter. These effects are modest, but they occur at the point where hydration, wetting and deposition may help establish the initial spatial template from which macrocolonies expand and biofilms grow. This disposition in W3110 bacteria might be related to reports in other bacteria, including the critical role of OAg in motility behaviours in *Myxococcus xanthus*, a model organism for studying social behaviours in bacteria.^34^ We measured that drops of *E. coli* suspensions containing OAg^+^ bacteria present a higher water activity at the seeding point but no longer during biofilm development (**Figure 2d**). While this confirms the hydrophilicity of the OAg and its contribution in retaining water around bacteria, it also suggests a role of OAg in bacteria surface motility.

Once biofilm development proceeds, restoring OAg affects biofilm morphogenesis in a strain-dependent way (**Figure 2b**). Throughout the biofilm development we observed a tendency of the OAg^+^ bacteria to spread further away than the OAg^-^ bacteria (**Figure 2b**). OAg^+^ bacteria tend to have a higher growth rate, meaning that their population grows faster, and they double their population faster than OAg^-^ bacteria (**Figure S1c**). Ziege et al^35^ observed that growing *E. coli* AR3110 biofilms on agar substrates with high water content (0.5 % agar) increased their spreading kinetics and reduced their wrinkling patterns. Wet substrates were proposed to decrease interfacial friction and promote motility. Here we propose that the presence of hydrophilic OAg at the surface of the bacteria and the resulting recruitment of water in their immediate surrounding could lead to similar effects, especially with the AR3110 strain (**Figure 2b** **and Figure S4a**). Indeed, the relative position of the bacteria in the seeding drop and in the biofilms during growth depend on the presence OAg, where the more hydrophilic OAg^+^ bacteria seem to show enhanced gliding capacities resulting in enhanced biofilm spreading.

The ECM data supports this morphogenetic switch. For instance, the addition of OAg could interfere with the production of ECM components.^34^ Indeed, biofilms revealed more compact ECM architecture in the presence of OAg+ bacteria (**Figure 4-6**). Moreover, AR3110 biofilms show clear ECM reorganisation when OAg is restored. In cross-sectional imaging, OAg+ colonies adopt a two-tier structure, with a weakly stained upper region over a strongly stained, compact lower region; mixed colonies lose the sharply defined layering seen in the OAg- state (**Figure 4**). A conservative physical implication is that the matrix may no longer behave as a single, mechanically continuous “load-bearing” structure across the full thickness of the biofilm. Instead, the data are consistent with mechanical cohesion being concentrated at the agar interface, while the upper region remains comparatively loosely connected. This redistribution may have contributed to the reduced wrinkling pattern observed in OAg+ AR3110 biofilms, as the hydrophilic OAg-rich cell surface may increase interfacial hydration and thereby reduce frictional coupling between the biofilm and the agar surface (**Figure 2a**). FRAP experiments showed that the presence of OAg on the surface of the bacteria seems to affect more ECM mesh density in AR3110 biofilms compared to W3110 biofilms (**Figure 5-6**). AR3110 biofilms showed an overall lower half time diffusion for the FTIC-dextran when the OAg was present (**Figure 5**). This result suggests the OAg might be impairing the formation of some ECM components to affect biofilm formation.

**Figure 6.**
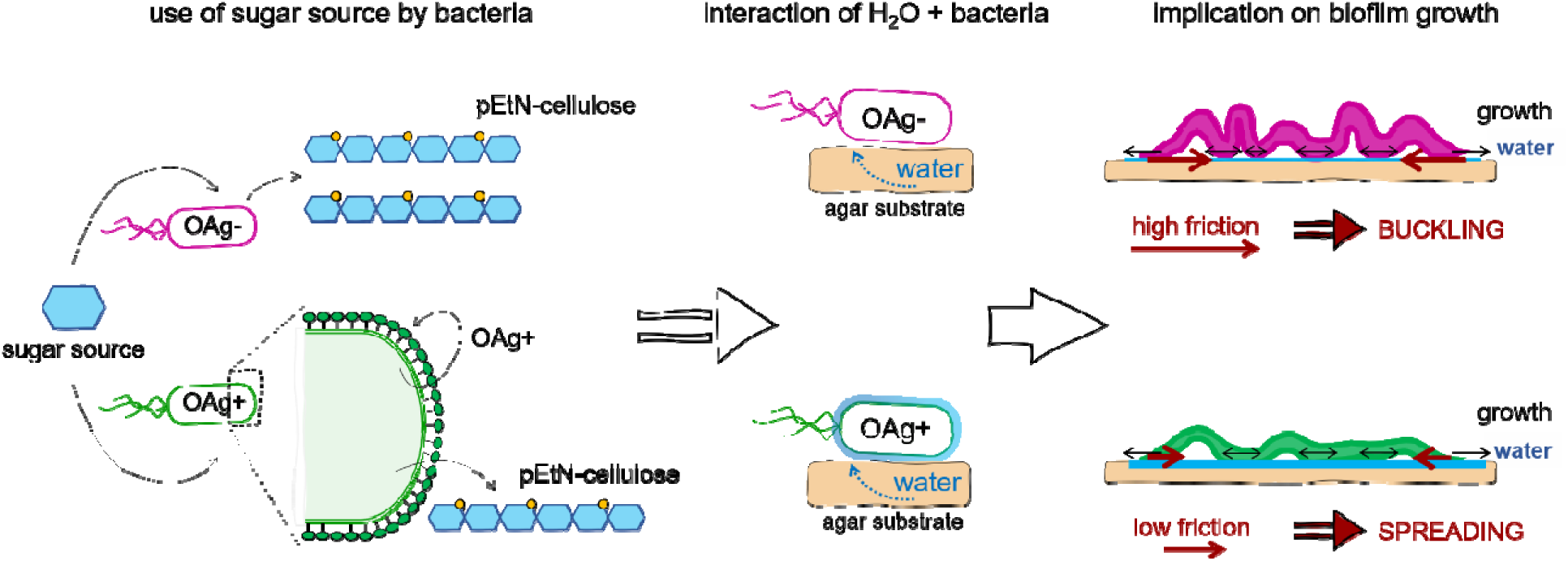
Scheme of the proposed mechanisms of the implication of OAg restoration.

As the FTIC-dextran diffusion time does not change significantly while in the W3110 biofilm, we suspected that the presence of OAg is more prone to impair the formation of pEtN-cellulose (absent in the ECM of W3110 biofilms), rather than fully preventing its synthesis (**Figure 5**). Evidence that OAg production can influence exopolysaccharide synthesis and biofilm formation has been observed in non-K-12 *E. coli* strains and other bacterial species. In *E. coli* O8, OAg alters bacterial surface properties and promotes biofilm formation under agitated conditions, while in *Actinobacillus pleuropneumoniae*, loss of OAg reduces biofilm formation and the production of exopolysaccharides.^36,37^ In our work, the protein component of these fibers did not seem to be affected by the presence of OAg, but the pEtN-cellulose portion in the AR3110 purified fibers, was altered depending on the presence of OAg (**Figure 6**). The presence of OAg on the bacteria surface seemed to impact the pEtN-cellulose content, which resulted in fibers with higher curli/pEtN-cellulose ratio (**Figure 6d**). Not only was OAg associated with a decreased amount of exopolysaccharide in AR3110 ECM, but also with changes in their structural organization as shown by the reduced crystallinity index (**Figure S6a**).

Our data allowed us to propose two non-exclusive mechanisms which could account for how OAg shapes the cellulose-dominant architecture in AR3110 (Figure 6). The first one involves interfacial mechanics between the substrate and the biofilms. Indeed, OAg is a highly hydrated surface brush that is well placed to modulate wetting, lubrication, and adhesive contacts at the agar interface.^38^ As such, reducing friction during biofilm expansion tends to favour lateral spreading versus vertical buckling.^35,39^ On this view, the enhanced AR3110 switch upon OAg restoration may reflect an additional effect of mechanical stress redistribution throughout the biofilm cross-section resulting from changes in the two-tier organisation and consistent with the region-specific FRAP behaviour.^27,38^ A second mechanism is ECM precursor allocation. Reinstating OAg biosynthesis plausibly competes for shared nucleotide-sugar resources that also feed extracellular polysaccharide synthesis. In AR3110, cellulose draws on UDP-glucose, a central node from which multiple nucleotide sugars required for OAg and other surface glycans are derived.^40^ Restoring OAg can therefore impose a new demand on a limited precursor pool and shift cellulose output or polymer properties, including crystallinity (Figure S6a). While this remains to be tested directly by quantifying nucleotide-sugar pools and cellulose output under matched growth conditions, our previous work shows that competition between surface-glycan pathways can alter bacterial physiology in Enterobacteriaceae species, for example, by limiting shared biosynthetic carrier and precursor pools.^41,42^ This provides a plausible explanation for why AR3110, in which pEtN-cellulose is a major ECM component, shows a significantly stronger morphogenetic response than W3110.

## Conclusion

Overall, our results strengthen the view that the bacterial cell envelope functions as a morphogenetic interface, where relatively small edits to surface chemistry can trigger large, community-scale architectural shifts.^14^ In this sense, OAg is not a cosmetic add-on in K-12, but a missing major envelope element that makes a substantial contribution to biofilm organisation and morphogenesis. Restoring it shows that biofilm morphology and matrix architecture can be shifted without major effects on planktonic growth. In other words, changing envelope state can rewrite how a biofilm organises itself. More broadly, these findings identify envelope state as a tractable design variable that could potentially be manipulated either to destabilise recalcitrant biofilms by disrupting the physical conditions that support organised growth, or to engineer structured and stable biofilms for biotechnology and bioremediation purposes.

## Materials and Methods

### Bacterial strain and growth

The strains and plasmids used in this study are described in Table 1. Salt-free lysogeny broth (LB) agar plates (15mm diameter) were prepared with 1.8% w/v of bacteriological grade agar−agar (Roth, 2266), supplemented with 1% w/v tryptone (Roth, 8952) and 0.5% w/v yeast extract (Roth, 2363). After agar pouring, the plates were left to dry for 10 minutes with the lid open and 10 minutes with the lid partially open to avoid future condensation. Each agar plate was left to rest for 48 hours before bacteria seeding. A suspension of bacteria was prepared from a single colony and grown overnight in LB medium at 37°C with shaking at 250 rpm. Each plate was inoculated with arrays of 9 drops of 5μL of bacterial suspension (OD_600nm_ ∼ 0.5 after 10x dilution). After inoculation, the excess of water evaporated from the drops and left bacteria-rich dry traces. Biofilms were grown for 5 days (∼120 h) inside an incubator at 28°C. The relative humidity in the incubator remained around 30 %RH. For mixed cultures, bacteria suspensions were mixed at a 1:1 ratio by OD_600nm_ measurements just prior to seeding. Wherever appropriate, antibiotics were added at the following concentrations: ampicillin (100 mg/L) and chloramphenicol (25 mg/L) for plasmid maintenance.

**Table 1.** Bacterial strains and plasmids used in this work

| Strain/Plasmid Name | Description | Source/Reference |
|---|---|---|
| W3110 | F- mcrA mcrB IN(rrnD-rrnE)1 lambda- | (Jensen, 1993) |
| AR3110 | Repaired pEtN-cellulose production | (Serra *et al.*, 2013) |
| MT3951 | W3110 OAg+, IS5 inactivated *wbbL* removed | This work |
| MT2930 | AR3110 OAg+, IS5 inactivated *wbbL* removed | This work |
| MT3749 | W3110 with pGFPe | This work |
| MT3595 | W3110 OAg+ with pQE30-mCherry | This work |
| MT3751 | AR3110 with pGFPe | This work |
| MT3597 | AR3110 OAg+ with pQE30-mCherry | This work |
| pQE30-mCherry | Leaky expression mCherry cloned into pQE30, ampicillin resistant | Renato Morona |
| pGFPe | Constitutively expressing GFPe cloned into the backbone of pWQ572, chloramphenicol resistant | This work |

### Bacteria growth kinetics

This experiment was performed in salt-free LB liquid media. Single colonies of *E. coli* K-12 AR3110 OA-, AR3110 OA+, W3110 OA-, and W3110 OA+ bacteria were first grown on LB agar and were then inoculated in 10 mL of salt free LB media in 50mL Falcon® tubes (one single colony per condition). The cultures were grown aerobically in a shaker (250 rpm) at 37 °C for 8 h. Bacterial growth was monitored by measuring the OD_600nm_ of each culture every 30 min. Three independent samples were tested for each condition.

### Bacterial genetics

The *wbbL* gene was amplified from pPR2191^21^ with *wbbL-F* (^5’^-ATGGTATATATAATAATC-^3’^) and K-12-*wbbL-R* (^5’^-TTATATTACGGGTGAAAA-^3’^), then electroporated into lambda-RED competent W3110 and AR3110 strains as previously described.^43^ A high titre stock of T4 phages (∼ 10^11^ PFU per mL) was mixed with a warm soft LB Lennox agar (7 g per L agar and supplemented with 5 mM CaCl_2_ and 0.2% w/v glucose) at a 1:30 ratio. The agar was then poured onto a standard LB Lennox agar plate containing 5 mM CaCl_2_. For selection, electroporated cells were collected after 3 hrs recovery and gently spread onto the settled soft agar, then grown overnight at 37 °C. In this case, any K-12 bacterium lacking the OAg surface encapsulation were lysed and eliminated by the highly virulent T4 phage. Candidate colonies were selected and validated by PCR, then confirmed by big dye sequencing. Plasmids were delivered into target strains by polyethylene glycol-mediated transformation procedure,^44^ with modification introduced from our recent work.^45^ Wherever appropriate, antibiotics were added at the following concentrations: ampicillin (100 mg/L) and chloramphenicol (25 mg/Lmg/L) for selection.

### Biofilm morphology, area, wet mass, water uptake and density

After 5 days of growth, at least six biofilms per condition were imaged with a stereomicroscope (AxioZoomV.16, Zeiss, Germany) using the tiling function of the acquisition software (Zen 2.6 Blue edition, Zeiss, Germany). To estimate the biofilm size, 6 independent biofilms were measured to calculate their projected area with Fiji software.^46^

Nine biofilms per strain were scraped from the respective agar substrates, placed in plastic weighing boats, and dried at 60°C for 3 h in an oven. Wet and dry masses (m_wet_, m_dry_) were determined before and after drying.^47^ To determine the water uptake (W_up_), we added Milli-Q water in excess (5 ml) to the biofilms from each condition, covered them with aluminum foils to avoid evaporation and left overnight. The water excess was removed and the biofilm samples were weighed again (m_rewet_). The estimation of W_up_ per dry gram of biofilm was done following **Eq. (1)**

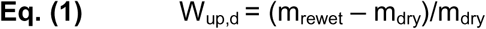

All procedures were carried out in four independent experiments.

To calculate biofilm density 5- 10 independent biofilms were randomly selected for imaging using the stereomicroscope. Assuming the biofilms have a consistent thickness and distribution across the plate, the mean dry mass of the plate (divided by 9 to approximate the unit mass of each biofilm) was divided by the calculated area of each biofilm to obtain the density, expressed in mg/cm^-2^.

### Biofilm fluorescence imaging

Biofilms using fluorescent-tagged bacteria (GFP tag for OA- strains and m-Cherry tag for OA+) were grown as described for 5 days. Six biofilms per condition were imaged with a stereomicroscope (AxioZoomV.16, Zeiss, Germany) using the tiling function of the acquisition software (Zen 2.6 Blue edition, Zeiss, Germany). The fluorescence signal from GFP was collected with the 38 high efficiency (HE) green fluorescent protein filter set (excitation: 470/40 nm; beam splitter: 495 nm; emission 525/50 nm). The exposure time was 300 ms. mCherry fluorescence was detected using the 63 He red fluorescent protein filter set (excitation: 572/25 nm; beam splitter: 590 nm; emission: 629/62 nm). The exposure time was 500 ms.

The cross-section of these biofilms were obtained as described by Siri et al.^48^ Briefly, the biofilms of interest were isolated by trimming the underlying agar substrate slowly immersed with 50°C hot liquid agar without added nutrients. The resulting agar−biofilm−agar sandwiches were then cut into ∼1 mm thick slices using a blade, and placed in thin glass slides. The slices of each biofilm were observed with a LEICA confocal microscope SP8 FALCON (Leica, Mannheim, Germany) with an oil immersion 63X objective (1.2NA) under sequencial excitation at 552 nm and collecting signal in the emission range 600-700 nm.

To image the biofilm extracellular matrix, six biofilms were grown on salt-free agar supplemented with the fluorescent dye Direct Red 23 (Pontamine Fast Scarlett 4b) (CAS 3441-14-13 Sigma-Aldrich, Germany) in a final concentration of 0.03 g.L^-1^.^48^ Cross-sections were obtained as mentioned above. The excitation for this experiment was set at 552 nm and collecting signal in the emission range 600-700 nm. For both confocal microscopy experiments, images were analyzed with the LAS X software. A total of 6 cross-sections per biofilm were imaged.

Fiji software was also used to analyze biofilm expansion.^46^ Each cross-section image was converted to 8-bit and the LUT was inverted, a threshold was established and the length of the cross-section was then measured using the straight-line tool. This length was defined as biofilm length (L_0_). Finally, the free-hand line tool was used to follow the path of wrinkles to define the wrinkles length (L_w_). The biofilm expansion length (L_e_) was calculated by **Eq. (2)**

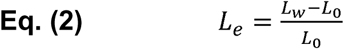

### Biofilm growth kinetics

For live imaging, biofilms were grown in a custom-made on-stage incubator installed on the motorized stage of an AxioZoomV.16 stereomicroscope (Zeiss, Germany). 3 × 3 and 2 × 2 tile regions were automatically recorded at 4–9 positions on a 15 cm Petri dish over the course of 100 h of biofilm development with 1 h intervals. Temperature and relative humidity inside the on-stage incubator were controlled and set to 28 °C and >90%, respectively.

Biofilm spreading area A(t) was analyzed automatically, using custom-written MATLAB codes (Matlab 9.7.0 R2019b, MathWorks, Natick, MA). Thresholding was applied to the intensity images to segment the biofilm area from the background. As image contrast increased due to biofilm growth, thresholding was possible from t > 10 h.

### Biofilm water activity timeline

Four biofilms were scrapped per plate and spread in a sample container to be measured in a water activity meter equipped with a resistive electrolytic sensor (LabMaster-aw neo, Novasina AG, Switzerland).^48^ Measurements started after the chamber reached 25 °C ± 1 °C, and the final water activity value (aw) was obtained once thermal equilibrium is reached between the water vapor phase in the chamber and the liquid vapor phase in the sample. Measurements were taken at the start of the experiment (seeding point – 0 days), two days after seeding, and at the endpoint of the biofilm growth (5 days after seeding). Triplicates were done each time.

### Fluorescence Recovery After Photobleaching (FRAP) on the biofilms

Dextran (polymers of anhydroglucose) labeled with fluorescein isothiocyanate (FITC) with an average molecular weight of 150 kDa (CAS No: 60842-46-8, Sigma-Aldrich, Germany) was dissolved in water to a final concentration of 15 mg/mL. Five-days old biofilms were stained with the FITC-dextran solution by adding 100 µL over their surface. The biofilm was then covered with aluminum foil and left to absorb the dye for 20 min at RT. After, cross-sections of each biofilm were obtained for the FRAP experiment. Measurements were taken with a confocal SP8 microscope equipped with 63× and 1.2 NA water immersion objectives (Leica, Mannheim, Germany). FITC was excited using the 488 nm laser, and FRAP measurements were performed using a FRAP booster at 20 °C. The measurements started with an acquisition of 10 s at 2 % laser intensity. Several 2µm-diameter circular regions of interest (ROI) of the biofilms were bleached with a pulse of 6 ms at 80 % laser intensity (**Figure 9**). After each bleaching, the recovery was acquired through 150 images over ∼ 43 s. Fluorescence intensities from ROIs corresponding to photobleaching were analyzed using Fiji. Curves were fitted as described by Mangiarotti et al.,^49^ using the following **(Eq. 3)**

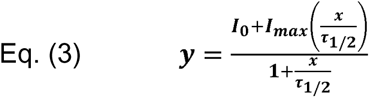

Where *I_max_* is the maximal intensity and is τ_1/2_ the halftime of recovery. Three independent biofilms were used for each condition. For *E. coli* K-12 AR3110 biofilms, seven ROIs were measured per biofilm for each region (top, middle, and bottom) (**Figure 9**). For *E. coli* K-12 W3110 biofilms, ten ROIs were measured per biofilm at random regions.

### ECM purification

Purification of the extracellular matrix components of the biofilms was carried out as described by Siri et al., 2026^12^ . Briefly, a total of 27 biofilms per strain (**∼** 1g of biofilm material) were scraped from the surface of the substrates. Samples were homogenized 5 times on ice with an XENOX MHX 68500 homogenizer for 1min at 2-min intervals. The bacteria were pelleted by centrifuging twice at 5000g at 4°C for 10 min and discarded. NaCl was added to a final concentration of 150 mM to the supernatant and the ECM components were pelleted by centrifuging at 12.000g at 4°C for 10 minutes. To maximize purity of the ECM components, 1 %SDS was added before a 45 min incubation at 37 °C. After, these components were washed in mili-Q water repeatedly by centrifuging at 19.000g at 4°C for 15min. The last resuspension was done in 0.1mL of Milli-Q water supplemented with 0.02% sodium azide. The suspensions were stored at 4°C for later use. The protein concentration in monomeric units of the protein component in the purified fibers was determined by the absorbance from an aliquot incubated in 8M urea at 25°C for 2h, a treatment leading to complete dissociation of the fibrils as verified by Thioflavin T measurements.^28^

### Transmission electron microscopy (TEM)

2μL of the purified components were adsorbed onto Formvar-coated carbon grids (200 mesh), washed with Milli-Q water, and stained with 1% (w/v) uranyl acetate for visualization. The samples were imaged in a JEOL-ARM F200 transmission electron microscope equipped with two correctors for imaging and probing. For the observations, we applied an acceleration voltage of 200 kV. More than 10 different images and 10 identified fibers per field were used to avoid subjectivity.

### Fluorescence spectroscopy: ThioT emission and Intrinsic fluorescence

The samples of purified components were normalized to a 5µM CsgA monomer concentration (as previously described) for all fluorescence spectroscopy experiments. Corrected steady-state emission spectra were acquired with a FluoroMax®-4 spectrofluorometer (HORIBA). All spectra were recorded at 25°C using a 3-mm path cuvette (Hellma® Analytics). For Thioflavin T (ThioT) measurements,1 mM probe in Glycine buffer, pH 8.2, was added to the samples. Spectra were acquired using λ_exc_ = 446 nm and spectral bandwidths of 10 nm. For intrinsic fluorescence experiments, spectra were acquired using λ_exc_= 280 nm and 5/5 nm slit bandwidths.

### Attenuated total reflectance Fourier transform infrared spectroscopy (ATR-FTIR)

IR spectra were acquired on a spectrophotometer (Vertex 70v, Bruker Optik GmbH, Germany) equipped with a single reflection diamond reflectance accessory continuously purged with dry air to reduce water vapor distortions in the spectra. Samples in Milli-Q water (∼ 3μL) were spread on a diamond crystal surface, dried under N_2_ flow to obtain each spectrum. A total of 64 accumulations were recorded at 25°C using a nominal resolution of 4 cm^−1^ as described by Siri et al., 2026.^12^

Spectra were processed using Kinetic software developed by Dr. Erik Goormaghtigh at the Structure and Function of Membrane Biology Laboratory, Université Libre de Bruxelles, Brussels, Belgium. Water vapor and side chain contributions were subtracted from each spectrum; baseline was corrected and area normalized between 1800 and 800 cm^−1^. The spectra were deconvoluted using Lorentzian deconvolution factor with a full width at the half maximum (FWHM) of 20 cm^−1^ and a Gaussian apodization factor with a FWHM of 30 cm^−1^ to achieve a line narrowing factor K = 1.5.^50^ Second derivative was performed on the Fourier self-deconvoluted spectra for further analysis. The curli-only fiber spectra were analysed as described in Siri et al., 2023.

### Circular Dichroism (CD) Spectroscopy

For CD spectroscopy experiments, samples were adjusted to a final concentration of 5 μM CsgA monomeric concentration in Milli-Q water. Spectra were recorded with a Chirascan CD spectrometer (Applied Photophysics, Leatherhead, Surrey, UK) using a quartz cuvette with a 1 mm pathlength (Hellma, Müllheim, Germany) between 190 and 250 nm wavelengths, with 1 nm step size, 1 nm bandwidth, and 0.7 s integration time per point. Background substraction was automatically done using Milli-Q water as background. The experiments were repeated thrice for each condition, where each measurement was an average of three scans.

## Statistical analysis

For statistical analysis, a Shapiro Wilk test was used to check for data normality. For data with no normal distribution, Kruskal-Wallis non-parametric test was performed. For data with normal distribution, a One-way ANOVA test was carried out. Details of each test are described in the legend of the figures.

## ACKNOWLEDGEMENTS

M.S. and Y.H. acknowledge support from the Max Planck Queensland Centre on the Materials Science for Extracellular Matrices. The authors also thank Christine Pilz-Allen for her technical support in the laboratories, Peter Werner and Heike Runge for their help in doing the transmission electronic microscopy experiments. The authors are also grateful to Eric Goormaghtigh from the SFMB group at the Université Libre de Bruxelles for providing the Kinetics Software. Open Access funding enabled and organized by Projekt DEAL (Max Planck Society).

## Notes

### Competing Interest Statement

The authors have declared no competing interest.

