## Supplementary Information for "On the significant role of O-antigen in *E. coli* biofilm morphogenesis"

*corresponding authors: msiri@unc.edu.ar / macarena.siri@mpikg.mpg.de and yaoqin.hong@jcu.edu.au


### Supporting Information



| | |
| --- | --- |
| Growth curves | Figure S1 |
| OAg+ bacteria spreading during biofilm development | Figure S2 |
| | Figure S3 |
| Biofilm matrix characteristics | Figure S4 |
| W3110 biofilms FRAP experiments | Figure S5 |
| ATR-FTIR analysis of purified fibers | Figure S6 |

### 1. *Growth curves*

Bacteria growth curves are useful for studying the kinetics of bacterial division over a given time period (**Figure S1a**) .[1] We centered our attention in the exponential phase of growth (shaded area in **Figure S1a**).[2] The exponential phase of the bacteria growth in liquid media gives useful information to understand the growth kinetics of biofilms (**Figure S1b**). With the data provided in **Figure S1a** we can estimate the specific growth rate ($\mu$) and doubling time ($T_d$) for bacteria (**Figure S1c**). While the specific growth rate accounts for changes in the population size time over time, the doubling time describes how long it takes for the population to double.[3]

We estimate the specific growth rate as (**Eq. S1**):

(**Eq. S1**)

$$\mu = \frac{lnOD_2 - lnOD_1}{t_2 - t_1}$$

Where “lnOD” is the natural logarithm of the bacteria optical density obtained experimentally, and “t” is the time point at which that specific OD was taken. The time point where selected at the beginning ($t_1$) and at the end ($t_2$) of the exponential phase. With this data we can then estimate the bacteria doubling time as (**Eq. S2**):

(**Eq. S2**)

$$T_d = \frac{ln2}{\mu}$$

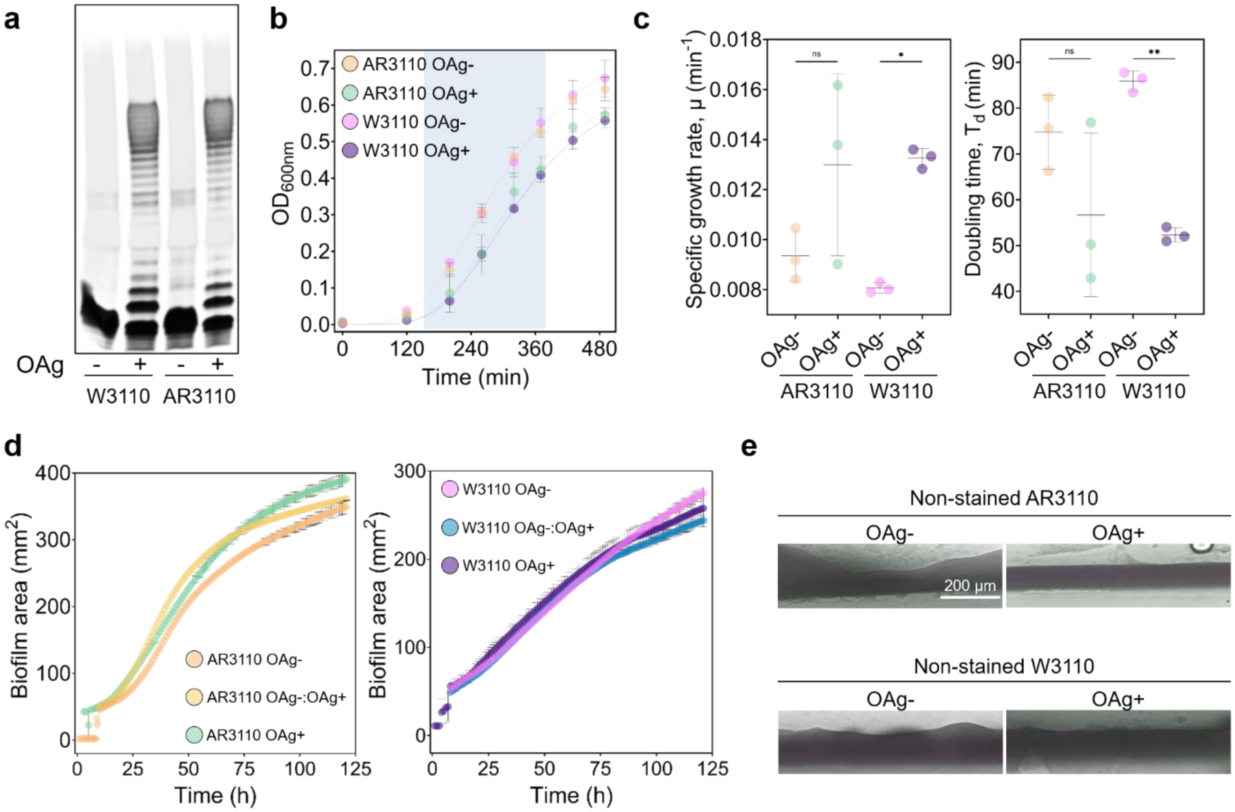


**Figure S 1. Biofilm general characteristics.** (a) Silver stained LPS SDS gel migration pattern confirmed restoration of O-antigen in W3110 and AR3110 by the chromosomal repair of otherwise defective *wbbL* gene (b) 8-hours optic density at 600 nm vs time plot of AR3110 and W3110 (OAg- and OAg+) bacteria growth curves in batch culture. (c) Bacteria specific growth and doubling time in liquid media calculated from the shaded area in panel (a) – exponential growth region of the bacteria growth curve.121-hour (d) growth curve for AR3110 and W3110 (OAg-, OAg-:OAg+, and OAg+) biofilms. (e) Control cross-section of non-stained biofilms for **Figure 2 and 3.**

### 2. *OAg+ bacteria spreading during biofilm development*

To assess the relative spreading and distribution of OAg+ bacteria (labelled with mCherry) compared to OAg- bacteria (labelled with GFP) during biofilm growth, we performed live imaging under bright field and fluorescent illumination. While biofilms obtained from co-seeding OAg- and OAg+ were the main focus of this experiment, OAg- and OAg+ biofilms served as controls to exclude reporter protein non-specific effects.

For each time point, we analysed the distributions of intensities in each fluorescence channel within the biofilm area (region of interest – ROI) obtained from the contrast of the bright field channel (**Figure 2a-b**). For this, we defined background values for the mCherry and GFP channels as their respective mean intensities outside of the ROI, and divided the pixel values of the mCherry channel by the mCherry background value, and the pixel values of the GFP channel by the GFP background value. We determined the GFP to mCherry ratio of the resulting corrected values, so that pixels >1 were dominated by GFP signal and pixels <1 were dominated by mCherry signal. This enabled us to locate and quantify the GFP and the mCherry areas as a function of time using 1 as the threshold value (**Figure S2a**) and display their respective proportion with respect to the total biofilm area (**Figure S2b**). Interestingly, the OAg- (GFP) and the OAg+ (mCherry) areas of the co-seeded biofilms evolved towards 50 % of the biofilm area. Finally, we plotted the mean values of the GFP to mCherry ratio (corrected) as a function of time to estimate how strong is the domination of each population in each pixel. We observed that while the mCherry channel seemed to plateau, the GFP channel kept on increasing in intensity (**Figure S3c**).

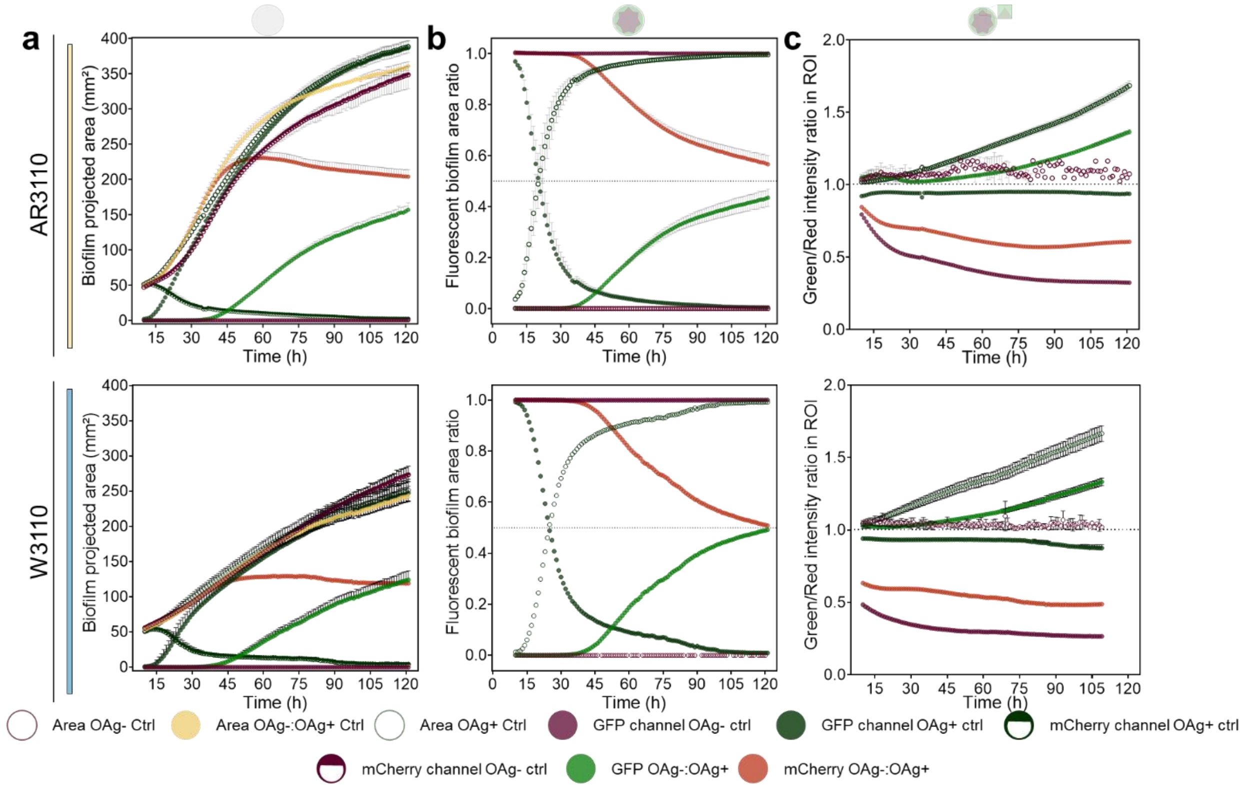


**Figure S 2 Spreading differences of OAg- vs OAg+ bacteria during biofilm development (121 hours).** (a) Biofilm porjected area of the OAg-, OAg-:OAg+, and OAg+ biofilms in brightfield channel, and green and red channels. (b) Biofilm area ratio during the biofilm growth between the green and red channel. (c) Dominance of the emission in green channel over the red channel. N=3 biofilms. Colour code: ○ OAg- biofilms area, ● OAg-:OAg+ biofilms area, ○ OAg- biofilms , ● OAg- biofilms in the green channel,

● OAg+ biofilms in the green channel, ◓ OAg- biofilms in the red channel, ◓ OAg+ biofilms in the red channel, ● OAg-:OAg+ biofilms in the green channel, and ● OAg-:OAg+ biofilms in the red channel

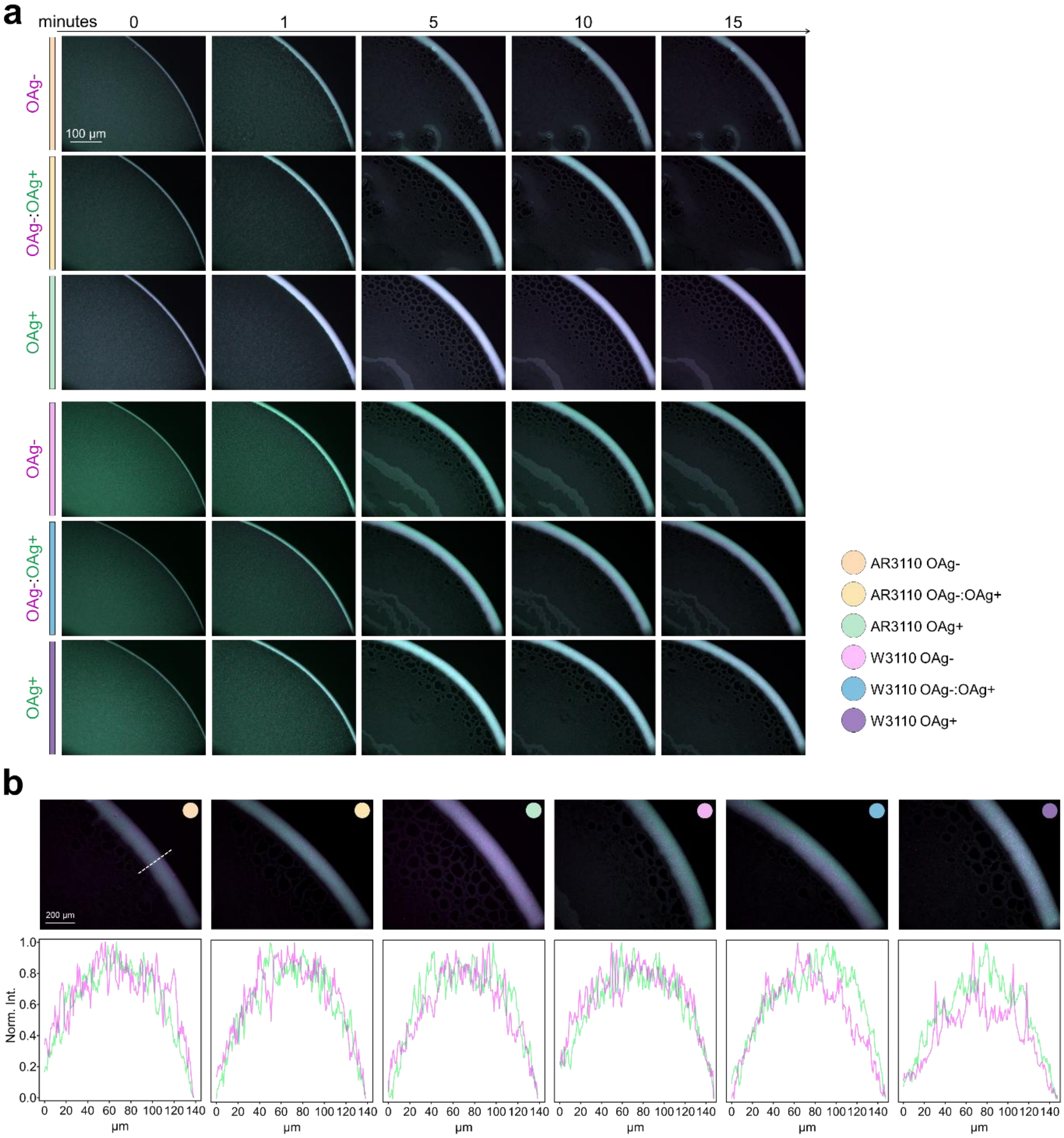


**Figure S 3 Interaction between bacteria and water at the initial biofilm stages.** (a) Kinetics of the drying process of the initial 5 µL bacteria suspension on the agar subtract (seeding). After seeding, the drying process was recorded for 15 minutes, taking an image every 30 seconds using a stereomicroscope. The bacteria were tagged with mCherry if they were OAg- or with GFP if they were OAg+ to differentiate one from the other. N=3. (b) Representative closeups of the end point of the experiment in (a) (top), where a profile of both mCherry, and GFP intensity was made following the dotted line shown in the first image (bottom).

#### *3. Biofilm matrix characteristics*

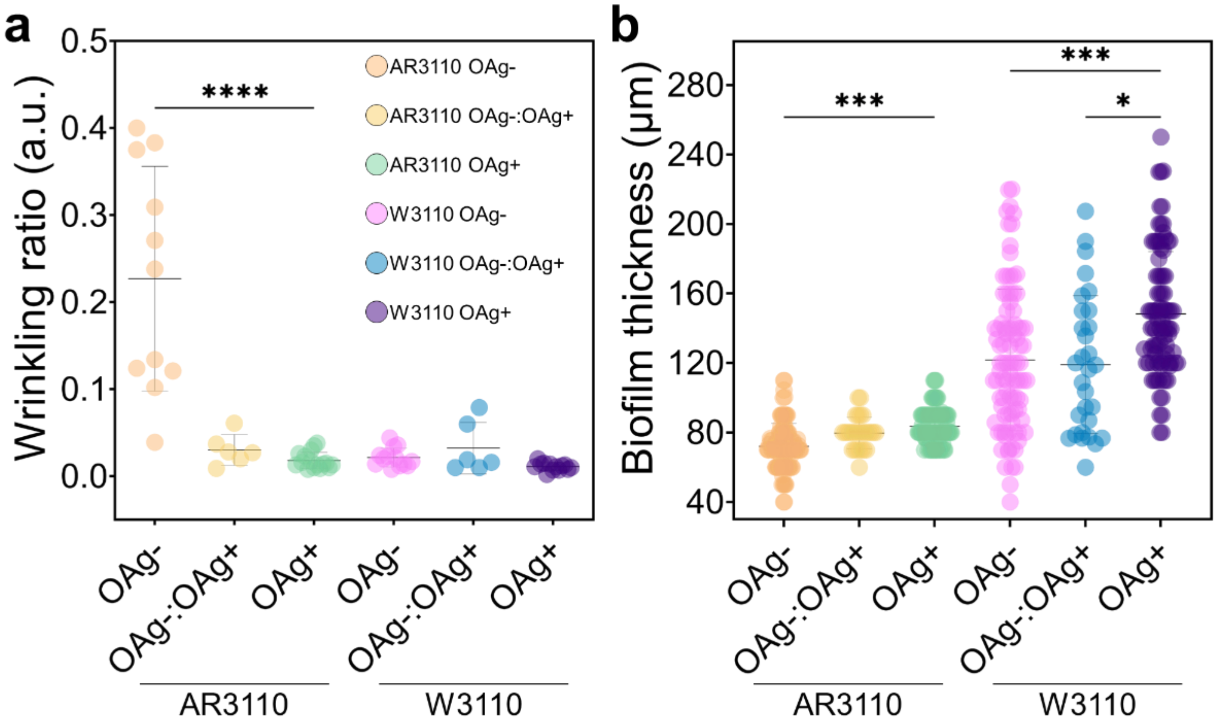


**Figure S 4 Biofilm matrix architecture**. (a) Wrinkling ratio of the *E. coli* biofilms. The ratio was calculated using the cross-section overview images in **Figure 2**. (b) Biofilm thickness. The statistical analysis was done with Man Whitney U test ($p<0.00=1$, **** | $p<0.001$, *** | $p<0.01$, ** | $p<0.05$, * | ns = non-significant)

### 4. *W3110 biofilms FRAP experiments*

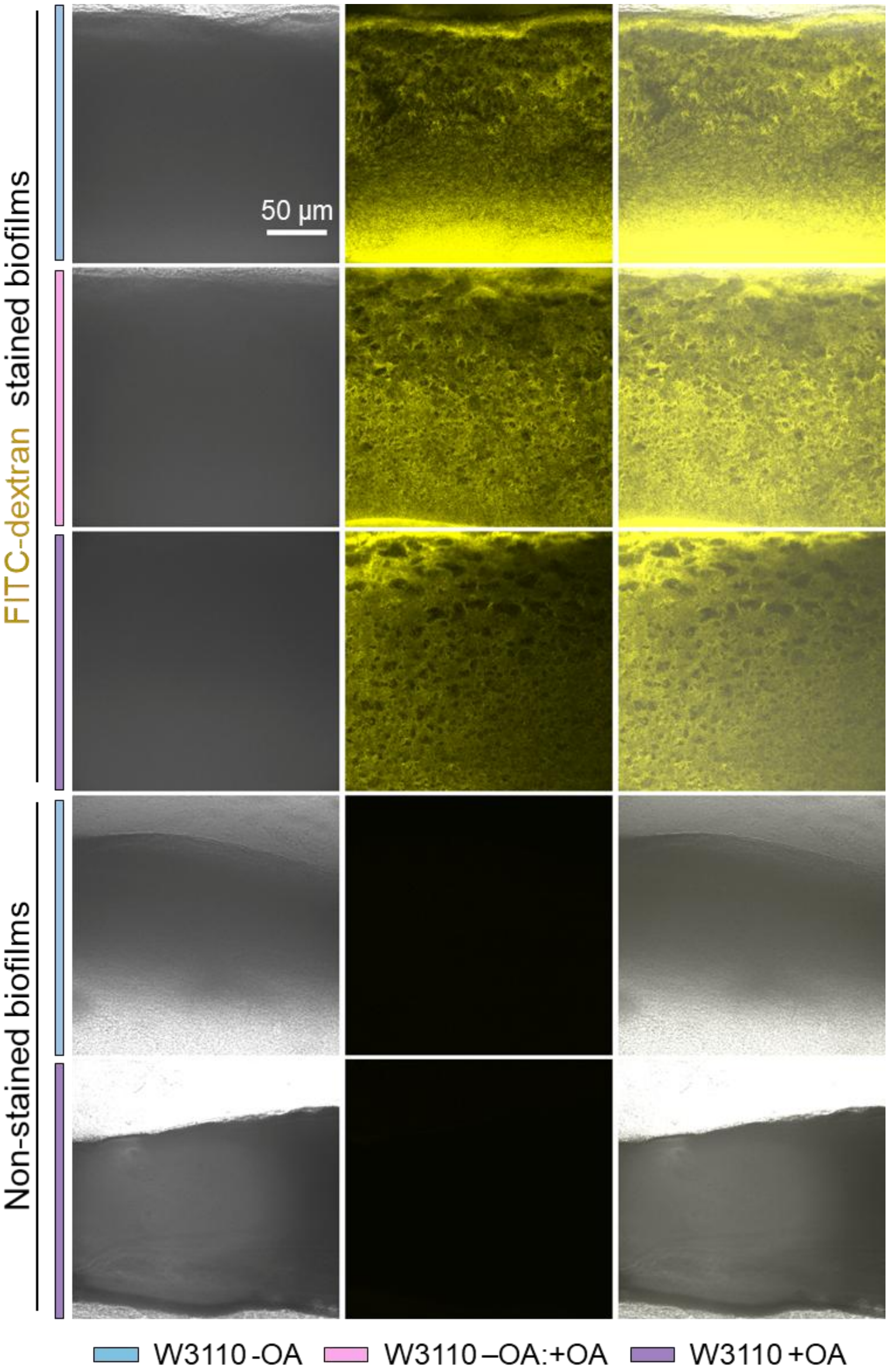


**Figure S 5. FRAP images for *E. coli* K-12 W3110 biofilms.** Control confocal images of the biofilm cross-sections used in this experiment with and without FITC-dextran staining.

### 5. *ATR-FTIR analysis of purified fibers*

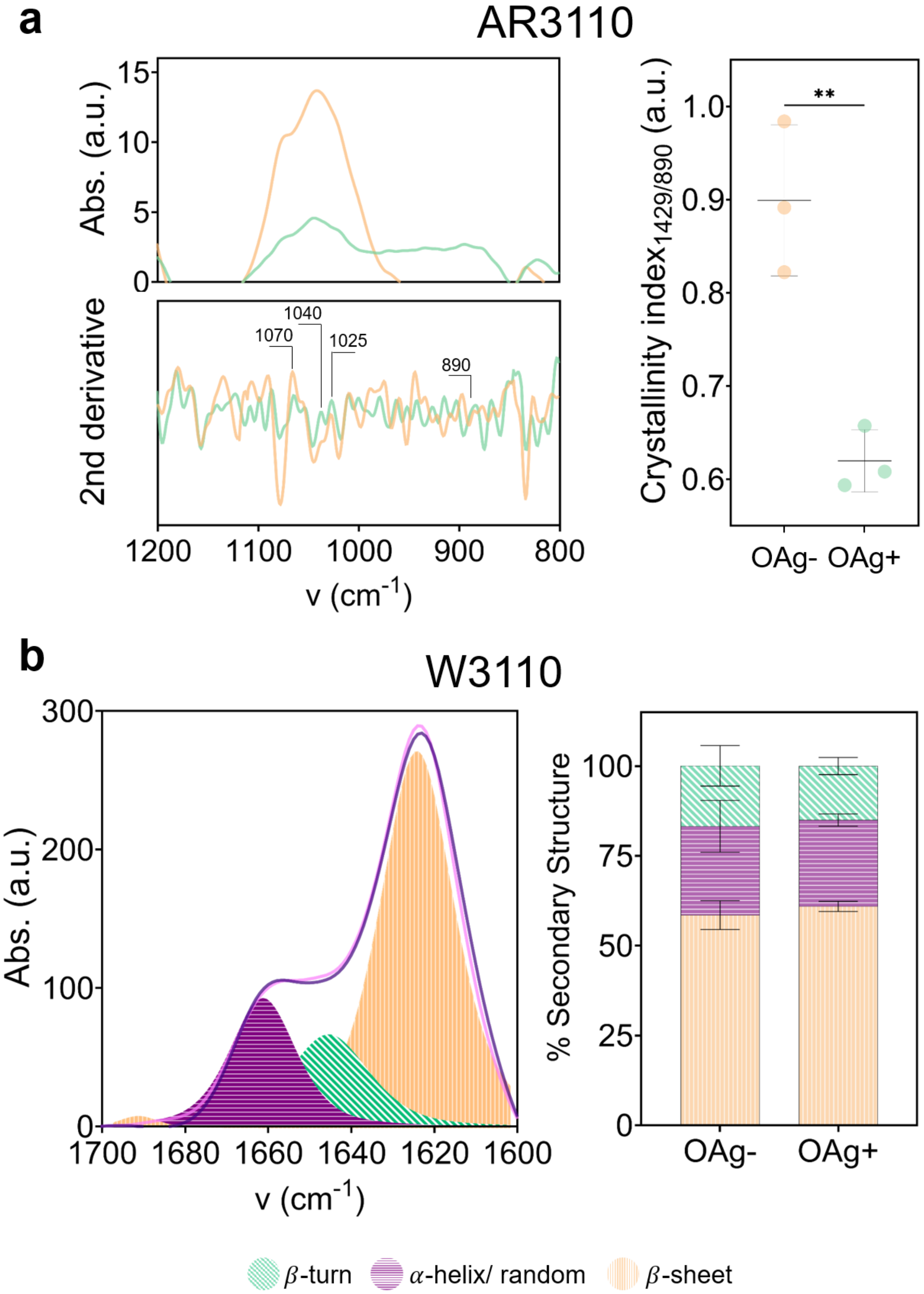



**Figure S 6 ATR-FTIR spectroscopy of purified fibers.** (a) ATR-FTIR spectra of the carbohydrate region for the AR3110 fibers with the second derivative spectra below (left). Crystallinity index of the modified cellulose in the left panel (right). (b) Fitted spectra of W3110 with the representation of the fitting for the different secondary structure elements, and the results from said fitting.
